# Same Context, Different Predictions and Perceptions: Predictive Processing in Language Comprehension Unfolds in Distinct Stages

**DOI:** 10.64898/2026.11.30.770114

**Authors:** Luigi Grisoni, Maria Palmieri, Gaia Palma, Giacomo Koch, Alessandro D’Ausilio, Luciano Fadiga

## Abstract

Neural activity preceding a word may reflect genuine anticipation or dependencies present in the context. To dissociate the two, we kept the context constant while varying its predictive use: in four EEG blocks, the same pictures preceded words that were their name, shared their initial letter, belonged to their semantic category, or were unrelated. Responses to identical pictures differed with the prediction they supported, carrying phonological information only when the initial letter was to be predicted. An anticipatory Prediction Potential (PP) emerged before word onset, modulated by semantic features only when these were prediction-relevant. Exact-word and initial-letter predictions reduced the N400, and only there did larger PPs predict greater reduction. Decoding revealed distinct codes for picture-evoked and anticipatory activity, and a word-evoked code diverging from the anticipatory one most clearly when the exact word was predicted. How a context is processed depends on how it will be used predictively.

## Introduction

Describing an object entails choosing, among the many true things that could be said about it, those that matter for a given purpose; in this sense, description is ultimately a process of choice^1^. The brain faces a similar problem: to keep track of the entities it encounters, it must represent them selectively, preserving some properties while leaving others unspecified^2–6^. Given ample evidence that the brain anticipates future events^7–12^, an unresolved question is how this representational selectivity links contextual processing to prediction^13–15^. This issue is especially relevant in language, where neural activity preceding a word may reflect either genuine anticipation^16–19^ or dependencies already present in the preceding context^14,20^. Because upcoming words can be decoded from dependencies present in the preceding stimulus alone, without any predictive mechanism^14^, a stronger test requires holding the contextual input constant while varying its predictive use^21^. Any resulting modulation of the response to the same context would indicate that contextual processing is shaped by how that information will be used to constrain upcoming input.

A related question concerns what is predicted. Prediction is thought to operate over multiple representational levels, including semantic, syntactic, orthographic, and phonological information^12,15,22,23^. Depending on the context, the information used to predict a word may specify its identity^17,24,25^, coarse semantic information^26,27^, word form^28,29^, or other properties^30–32^. The Representation of Membership framework (RoM^15,21^) makes this explicit: what is predicted is not a generic template of the expected item, but the features through which it belongs to its context, which may comprise the whole item, in the reading made relevant by the context, or only some of its features. The same word may therefore be predictable for different reasons, allowing the information used to construct a prediction to be dissociated from the identity of the expected item.

A further ambiguity concerns the relationship between pre-word predictive activity (Prediction Potential, PP^18,33^) and the response elicited by the word^34–36^. Representational similarity between activity before and after word onset has been taken as evidence for predictive preactivation^37^, whereas a recent study found limited overlap between pre- and post-onset representations and questioned whether pre-onset activity reflects preactivation^38^. However, representational similarity may not be a necessary criterion for prediction: the function of anticipation is to alter the processing of future input, so that the response to the expected word should be modified, and potentially reduced, as a function of what was predicted^24,34,35,39,40^. Post-word modulation, such as that of the N400^41^, should therefore depend not simply on whether a prediction was available, but on its content and precision^42,43^. Here, precision refers to how completely a prediction specifies the upcoming input, that is, which and how many of its features are anticipated. In predictive coding, precision denotes the inverse variance of a predicted distribution^40^; a prediction can therefore be precise for some features and imprecise for others, and its overall precision reflects which and how many features it constrains. Expecting a specific word (e.g. “dog”) specifies its form and the reading of its meaning made relevant by the context (a dog to be stroked rather than one to be feared). Expecting only its initial letter may be held with equal confidence, but is precise for a single feature of the word form while leaving its meaning unconstrained. Expecting a member of a semantic category specifies only coarse semantic information, with essentially no expectation about form. Precision in this sense differs from contextual constraint and cloze probability, which describe how probability is distributed over whole-word candidates^44,45^.

These considerations generate four hypotheses. First, if contextual information is processed according to its predictive use, the brain should describe physically identical contextual stimuli differently depending on the information required to constrain the upcoming word, so that the same pictures evoke different neural responses across predictive contexts. Second, the PP should vary with the relation through which the word becomes predictable, even when the expected word is held constant. Third, if the N400 is functionally linked to predictive processing^24,36,43^, its modulation should scale with precision, being strongest for identity-predictions and weaker or absent for form-based and semantic predictions, and should be systematically related to the preceding PP^24,46^. Finally, if contextual processing, anticipation, and word processing are distinct stages rather than a single sustained representation, activity at each stage should differ not only in timing but also in the neural code it carries. To test these predictions, the same 84 pictures and 84 written words (Table S1 in Supplemental Information) were presented to all participants in four blocks of counterbalanced order, which differed only in the relationship between picture and word (**Figure 1a-d**): the word was the name of the depicted object (identity-prediction), began with the same letter as that name (orthographic-prediction), belonged to the same semantic category (semantic-prediction), or was unrelated to the picture (no-prediction). This paradigm does not reproduce natural reading, in which constraints accumulate incrementally and are rarely made explicit; it was designed to isolate the use of an identical context to constrain an upcoming word in different ways. Participants were informed of the relationship before each block but were never asked to anticipate the word or any of its properties, and no response to the words was required. Any anticipatory activity would therefore arise from the known relation rather than from task demands, which would otherwise confound anticipation with strategic or response preparation. Moreover, because the same pictures and words appeared in every block, stimulus repetition and maintenance of the picture in memory should affect all contexts alike, and cannot by themselves account for differences among predictive contexts. Univariate and multivariate (decoding) analyses were used to characterize each stage and the relationships among them.

**Figure 1.**
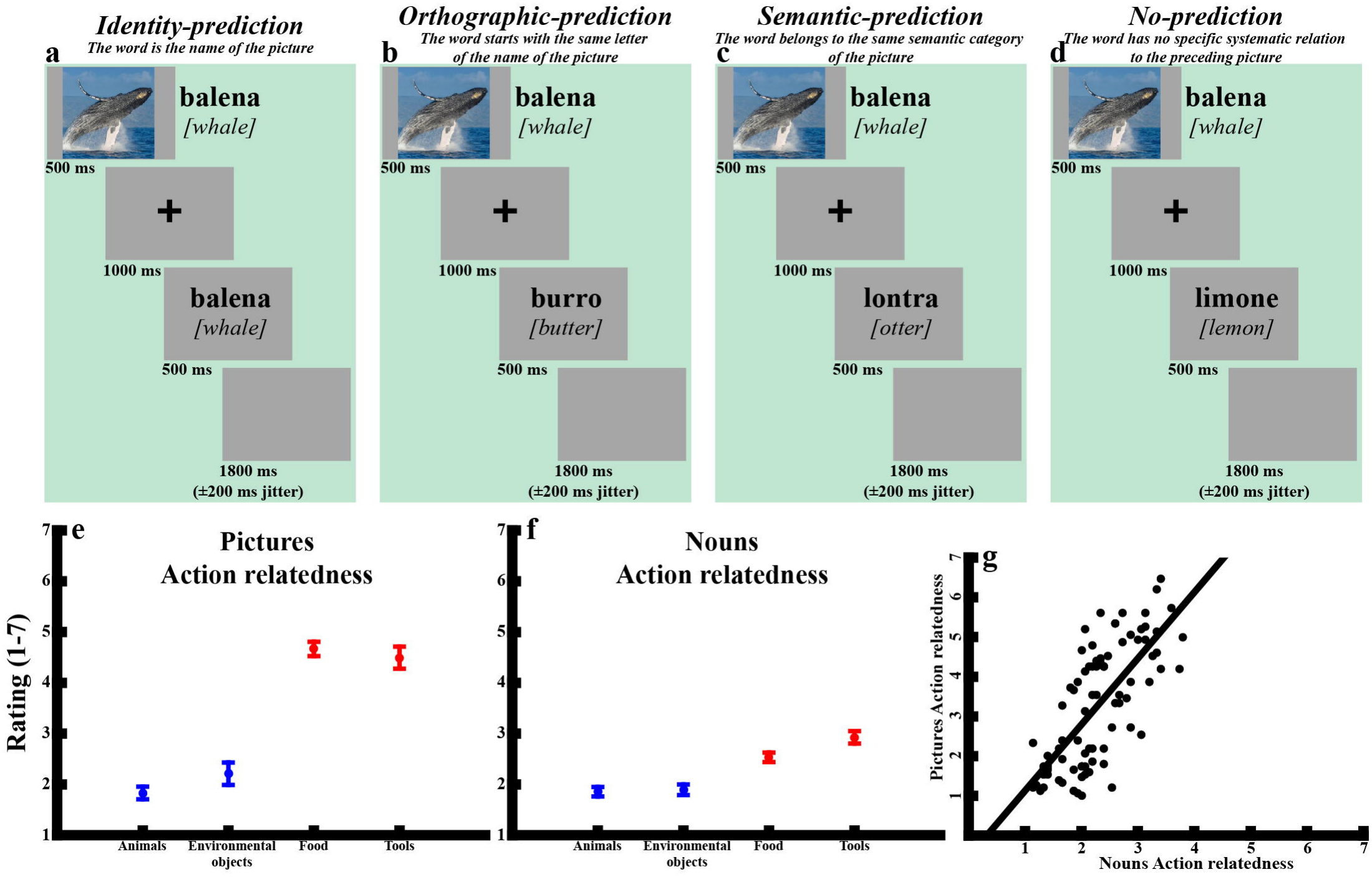
Experimental design and stimulus characterization. (**a-d**) Schematic representation of the four experimental blocks, illustrated using the same example picture (*whale*) across conditions. In the identity-prediction block (**a**), the picture was followed by its corresponding name (e.g., ***balena*** [whale]). In the orthographic-prediction block (**b**), the subsequent word began with the same initial letter as the picture name (e.g., ***burro*** [butter]). In the semantic-prediction block (**c**), the word belonged to the same semantic category as the depicted object (e.g., ***lontra*** [otter]). In the no-prediction block (**d**), picture and word were not systematically related (e.g., ***limone*** [lemon]). English translations shown in square brackets are provided for illustration only and were not presented to participants. (**e**) Mean action-relatedness ratings for pictures across the four semantic categories. Animals and environmental/architectural objects constituted the lower action-relatedness categories (**blue**), whereas food and tools constituted the higher action-relatedness categories (**red**). (**f**) Corresponding action-relatedness ratings for the nouns associated with the same four semantic categories. Picture and noun ratings were obtained from independent participant samples. These action-relatedness ratings were used to define the semantic factor in the EEG analyses, contrasting action-related with non-action-related items. (**g**) Across the 84 items, action-relatedness ratings for pictures and their corresponding nouns were strongly correlated despite having been collected from separate samples (*r* = 0.71, *p* < 0.001).

## Results

Analysis windows, electrode groupings (Anterior-Posterior Gradient levels 1-6, Laterality positions 7, 3, z, 4, 8) and statistical procedures are detailed in Materials and Methods.

### Contextual processing is shaped by future predictive use

We first examined neural activity during the initial 400 ms of picture presentation (**Figure 2a**). Cluster-based permutation tests revealed more negative frontal ERPs in all three predictive contexts than in the no-prediction context, from ∼190 to ∼400 ms after picture onset (identity-prediction: 189-347 ms, *p = 0.0098*; orthographic-prediction: 190-400 ms, *p = 0.0036*; semantic-prediction: 213-326 ms, *p = 0.0386*; cluster-corrected). Because the pictures were physically identical across contexts, these differences indicate that the same visual input was processed according to its predictive use.

**Figure 2.**
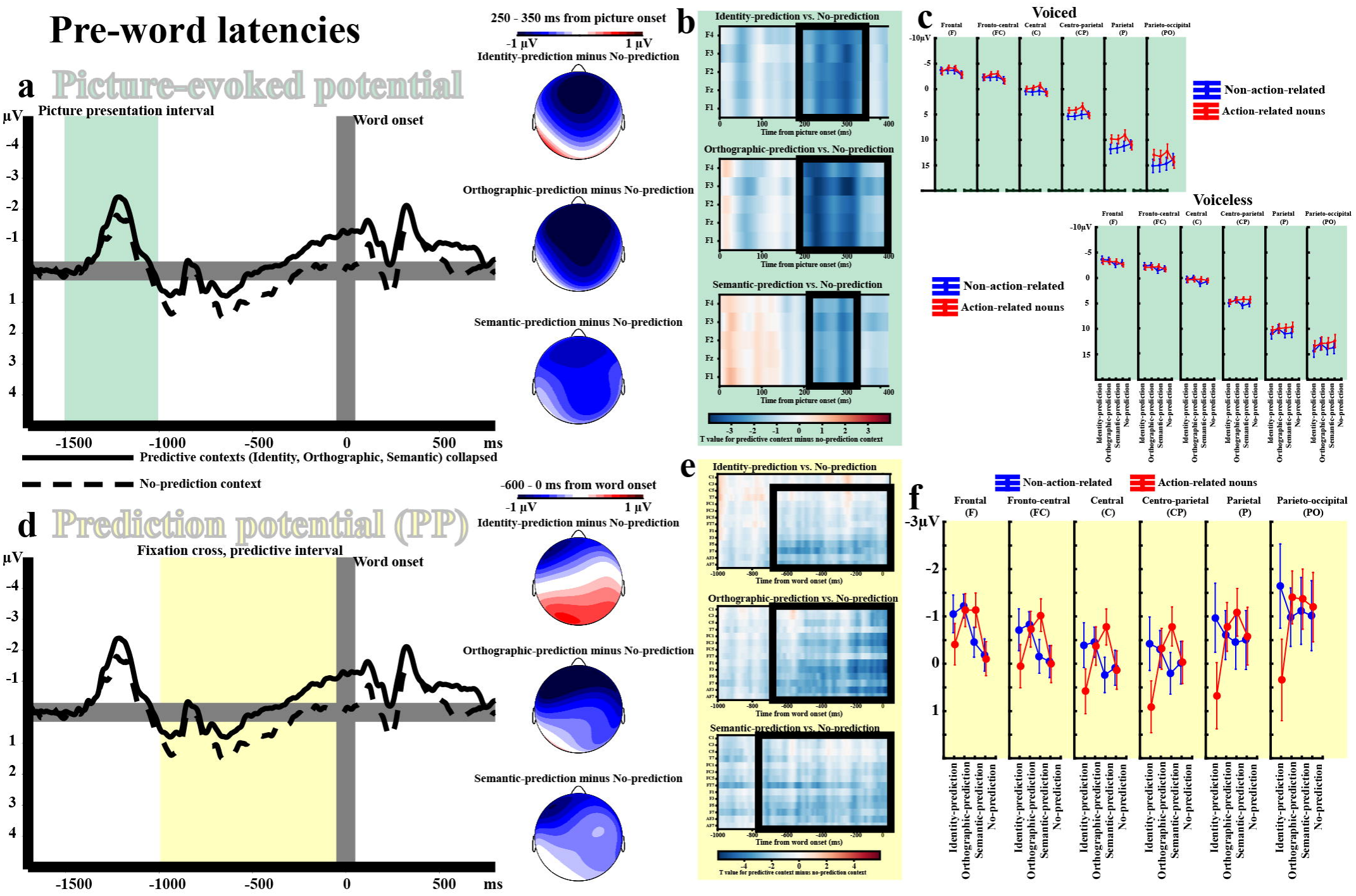
Pre-word neural activity during contextual picture processing and anticipatory prediction. (**a**) Grand-average ERPs for the three predictive contexts collapsed together (**solid line**) and the no-prediction context (**dashed line**), time-locked to word onset. The green shaded interval indicates picture presentation, from -1500 to -1000 ms relative to target-word onset. Scalp voltage maps show predictive-minus-no-prediction differences separately for identity, orthographic, and semantic-prediction, averaged over 250-350 ms after picture onset. (**b**) Spatiotemporal cluster-based permutation results for picture-evoked activity, shown from top to bottom for identity-prediction, orthographic-prediction, and semantic-prediction relative to no-prediction. Colour indicates *t* values, and black outlines delimit significant negative clusters in which predictive contexts elicited more negative activity than the no-prediction context. (**c**) Context x Semantic Features x Voicing x Anterior-Posterior Gradient interaction for mean picture-evoked amplitude measured 250-350 ms after picture onset. Blue lines indicate non-action-related semantic categories and red lines action-related categories; voiced and voiceless picture names are shown in the upper and lower panels, respectively. (**d**) Grand-average ERPs for the same predictive and no-prediction contexts during the anticipatory interval. The yellow shaded interval indicates the 1000-ms fixation period preceding target-word onset. Scalp voltage maps show predictive-minus-no-prediction differences for identity, orthographic, and semantic-prediction, averaged over the last 600 ms before word onset. (**e**) Spatiotemporal cluster-based permutation results for the prediction potential (PP), shown from top to bottom for identity-prediction, orthographic-prediction, and semantic-prediction relative to no-prediction. Colour indicates *t* values, and black outlines delimit significant negative clusters in which anticipatory activity was more negative than in the no-prediction context. (**f**) Context x Semantic Features x Anterior-Posterior Gradient interaction for mean PP amplitude from -600 to 0 ms. Blue lines indicate non-action-related words and red lines action-related words. Error bars indicate standard error of the mean (SEM).

To determine whether picture processing was selectively modulated by information relevant to its predictive use, mean amplitude 250-350 ms after picture onset was entered into a Context x Semantic Features x Voicing x Anterior-Posterior Gradient x Laterality ANOVA, with trials grouped according to the pictures rather than the words that followed them. A Context x Semantic Features x Voicing x Gradient interaction (*F_15,450_ = 4.13*, *adjusted p = 0.007*, ε *= 0.25*, η*p² = 0.12*) showed that the influence of semantic and phonological properties varied with predictive context. Follow-up multivariate contrasts within each context (Bonferroni-corrected; **Figure 2c**) revealed a Semantic Features x Gradient interaction in the identity-prediction (*p corrected = 0.032*) and no-prediction contexts (*p corrected = 0.030*), a trend in the semantic-prediction context (*p corrected = 0.054*), and no semantic modulation in the orthographic-prediction context (*p corrected = 0.444*). Conversely, the Voicing x Gradient interaction was significant only in the orthographic-prediction context (*p corrected = 0.011*; all other contexts *p corrected > 0.1*). Full statistics and the remaining effects of the ANOVA are reported in Supplemental Information.

Thus, picture-evoked activity showed feature-specific modulation that depended on predictive context. Phonological information (initial voicing) was expressed only when the initial letter of the upcoming word was to be predicted. Semantic modulation was present in the identity-prediction and no-prediction contexts, showed a trend in the semantic-prediction context, and was absent in the orthographic-prediction context, in which prediction depended on the form of the picture name. Semantic information about the picture may therefore be processed by default, unless the context directs processing toward the form of its name. Because this dissociation concerns which stimulus dimensions modulated the response rather than its overall magnitude, it cannot be attributed to a general difference in attention or engagement across blocks.

A Context x Block-Order interaction was also observed for picture-evoked amplitude (*F_9,81_ = 6.5*, *adjusted p < 0.001*, η*p² = 0.42*; Supplemental Information). Because block order was counterbalanced across serial positions, the effects of Context reported above represent averages over positions. EMG activity did not differ across contexts in this window (*BF*□□≈ *44.7*; Supplemental Information), arguing against covert articulation.

### Anticipatory activity emerges as a distinct process tuned to content and precision

To examine predictive processing preceding the upcoming word (**Figure 2d**), cluster-based permutation tests were conducted over a left anterior and frontocentral electrode set. Significant negative clusters emerged in all three predictive contexts, but only during the later portion of the analysed interval (**Figure 2e**): relative to no-prediction, PP was more negative from -678 ms to word onset during identity-prediction (cluster-corrected *p = 0.026*), from -683 ms during orthographic-prediction (*p = 0.0052*), and from -763 ms during semantic-prediction (*p = 0.0108*). Because cluster-based tests do not establish the precise onset or spatial extent of an effect, differences among the predictive contexts were examined directly using repeated-measures ANOVAs, testing whether anticipatory activity varied with the content and/or precision of the prediction^22,31^.

A 2 x 4 (Latency x Context) ANOVA comparing an early (-900 to -800 ms) and a late (-100 to 0 ms) pre-word interval confirmed that the PP developed during the anticipatory interval. Activity became more negative from the early to the late interval in all three predictive contexts (all corrected *p_s_ < 0.001*) but not during no-prediction (Latency x Context: *F_3,90_ = 3.13*, *adjusted p = 0.03*, ε *= 0.99*, η*p² = 0.09*; predictive vs no-prediction contrast: *F_1,30_ = 18.02, p < 0.001*, η*p² = 0.38*). In the early interval, activity did not differ across contexts (*F_3,90_ = 0.79*, *adjusted p = 0.46*, ε *= 0.75*, η*p² = 0.03*; *BF*□□ ≈ *277.1*). Thus, PP emerged during the anticipatory interval rather than reflecting a continuous difference extending from picture processing to word onset.

To determine whether PP contained information about the expected word, mean amplitude from -600 to 0 ms was entered into a Context x Semantic Features x Voicing x Anterior-Posterior Gradient x Laterality ANOVA. Two critical interactions emerged: Context x Semantic Features x Gradient (*F_15,450_ = 4.07*, *adjusted p = 0.005*, ε *= 0.29*, η*p² = 0.12*) and Context x Voicing x Gradient (*F_15,450_ = 2.67*, *adjusted p = 0.04*, ε *= 0.31*, η*p² = 0.08*); both were also significant during the final 100 ms before word onset (Supplemental Information). Bonferroni-corrected planned comparisons of the two semantic conditions at each anterior-posterior level (**Figure 2f**) showed semantic modulation at parietal and parieto-occipital levels in the identity-prediction context (Gradients 5-6, *p corrected* ≤ *0.023*), and no semantic differences at any level in the orthographic-prediction or no-prediction contexts (all *uncorrected p > 0.49*). In the semantic-prediction context, the effect was distributed over fronto-central levels, strongest at central electrodes (Gradient 3: *p uncorrected = 0.009*), but fell just above the corrected threshold (*p corrected = 0.054*). Direct comparisons showed that the semantic effect differed between identity- and semantic-prediction at centro-posterior levels (Gradients 3-6, all *p corrected* ≤ *0.04*), with opposite directions in the two contexts (**Figure 2f**). Thus, semantic modulation of the PP was absent when semantic information was irrelevant to prediction, and its topography depended on the precision with which the upcoming word could be predicted. The Context x Voicing x Gradient interaction did not yield reliable simple effects (Supplemental Information).

A Context x Block-Order interaction was also observed for the PP (*F_9,81_ = 4.14*, *adjusted p < 0.001*, η*p² = 0.31*; Supplemental Information). EMG activity did not differ across contexts in the anticipatory interval (*BF*□□ ≈ *521.7*; Supplemental Information).

### Word-evoked processing varies with prediction resolution

We first examined word-evoked activity using the original epoch baseline (-1700 to -1500 ms), thereby preserving anticipatory activity preceding word onset. Cluster-based permutation tests from 200 to 600 ms over frontal and parietal electrodes showed that identity-prediction reduced negativity relative to no-prediction from ∼270 to ∼488 ms (cluster-corrected *p = 0.004*; **Figure 3d**). Orthographic-prediction produced a cluster from ∼200 to ∼365 ms (*p = 0.018*) in the direction opposite to the canonical N400 reduction, reflecting the carry-over of the preceding anticipatory negativity into the early post-word interval. Semantic-category prediction yielded no significant cluster.

**Figure 3.**
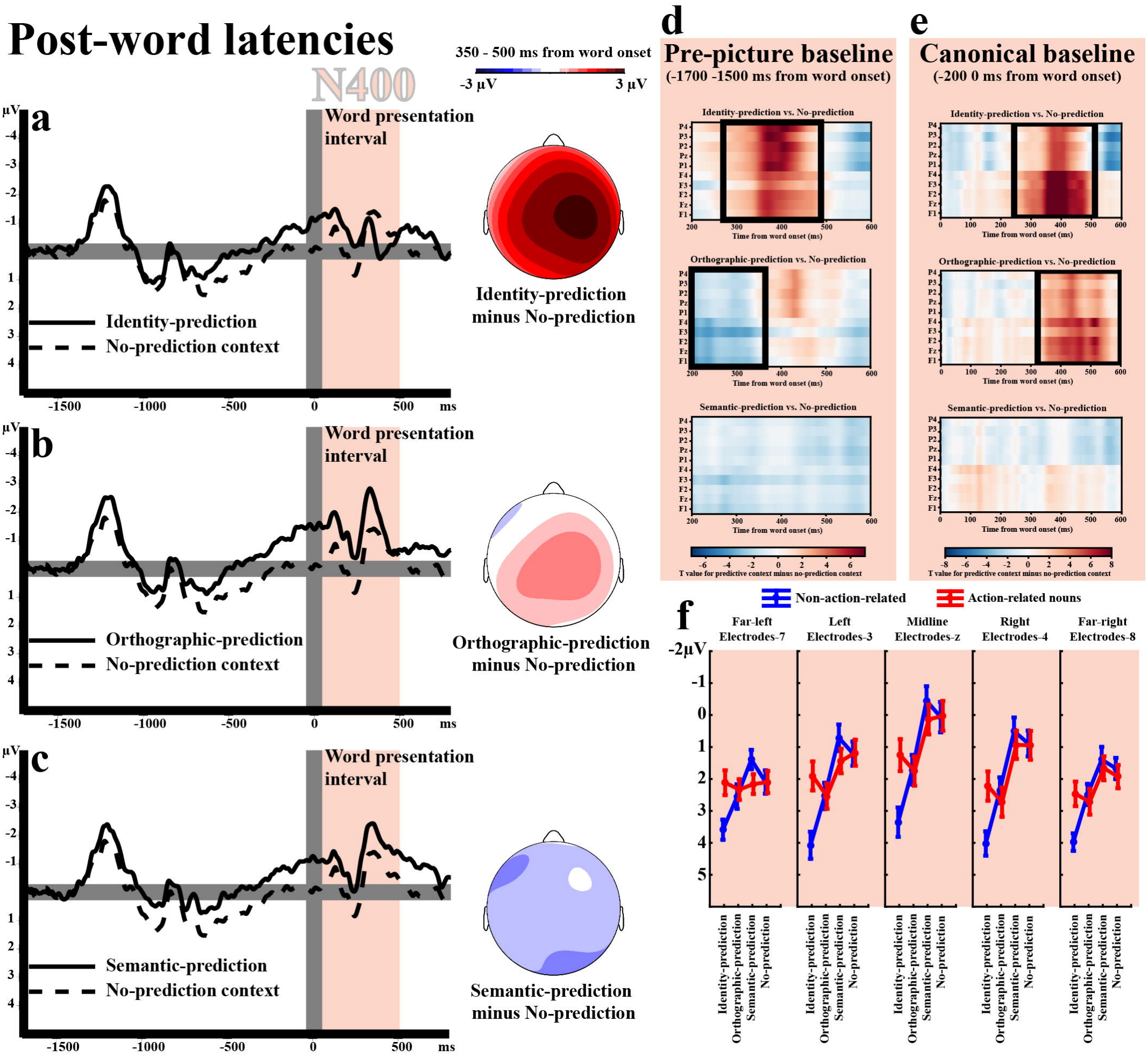
Word-evoked N400 responses as a function of predictive context. (**a-c**) Grand-average ERPs comparing each predictive context with the no-prediction context: identity-prediction (**a**), orthographic-prediction (**b**), and semantic-prediction (**c**). (**d**) Spatiotemporal cluster-based permutation results for the N400 computed using the original pre-picture baseline (-1700 to -1500 ms relative to word onset), thereby preserving anticipatory activity present before the target. Results are shown for identity-, orthographic-, and semantic-prediction relative to no-prediction; colour indicates *t* values, and black outlines delimit significant clusters. (**e**) Corresponding cluster-based permutation results after applying the canonical pre-word baseline (-200 to 0 ms), which removes amplitude differences already present immediately before word onset. (**f**) Context x Semantic Features x Laterality interaction for mean N400 amplitude measured from 350 to 500 ms after word onset using the canonical pre-word baseline. Blue lines indicate non-action-related words and red lines action-related words. Error bars indicate standard errors of the mean (SEM).

Because the PP extended up to word onset, the analysis was repeated after re-baselining to the conventional -200-to-0-ms pre-word interval, which references each context to its own pre-target level (**Figure 3e**). Under this baseline, no-prediction elicited a more negative response than identity-prediction from ∼244 to ∼512 ms (*p cluster-corrected = 0.0002*), and a reduction emerged following orthographic-prediction from ∼323 to ∼600 ms (*p = 0.0002*). Semantic-category prediction again did not differ from no-prediction, and a Bayesian comparison of mean N400 amplitude (350-500 ms, 30-electrode grid) provided moderate evidence for the absence of a difference (*BF*□□ ≈ *4.04*, *t*□□ *= -0.745*, *p = 0.462*). Mean amplitude in the 350-500 ms window under the original pre-picture baseline confirmed a graded effect of Context (*F_3,90_ = 13.56*, *adjusted p < 0.001*, ε *= 0.81*, η*p² = 0.31*): the N400 was smallest following identity-prediction, intermediate following orthographic-prediction (*p corrected = 0.002*), and larger following semantic-category prediction (*p corrected = 0.01*), which did not differ from no-prediction (*p uncorrected = 0.15*). This graded pattern (i.e., strongest for identity-, intermediate for orthographic-, and absent for semantic-category prediction) indicates that word-evoked processing varied with the content and resolution of the preceding prediction.

Mean N400 amplitude (350-500 ms; canonical baseline) was then entered into a Context x Semantic Features x Voicing x Anterior-Posterior Gradient x Laterality ANOVA, which revealed Context x Semantic Features x Laterality (*F_12,360_ = 2.50*, *adjusted p = 0.03*, ε *= 0.52*, η*p² = 0.08*) and Context x Voicing x Gradient interactions (*F_15,450_ = 4.98*, *adjusted p = 0.002*, ε *= 0.28*, η*p² = 0.14*). Bonferroni-corrected planned comparisons (**Figure 3f**) showed that, in the identity-prediction context, semantic modulation was significant at all five laterality positions (*all p corrected* ≤ *0.008*). No semantic modulation was detected in the orthographic-prediction or no-prediction contexts (*all uncorrected p* ≥ *0.384*), and in the semantic-prediction context a nominal effect at far-left electrodes (*p uncorrected = 0.037*) did not survive correction (*p corrected = 0.183*). The semantic effect under identity-prediction differed from that under orthographic-prediction at four of five positions (*all p corrected* ≤ *0.026*), and from semantic-prediction and no-prediction at all five (*all p corrected* ≤ *0.017* and ≤ *0.028*, respectively). This semantic modulation occurred within the overall N400 attenuation observed under identity-prediction: the semantic properties of the word modulated the degree of attenuation when its identity had been predicted with high precision.

For the Context x Voicing x Gradient interaction, the Voicing x Gradient profile under identity-prediction did not differ from that under orthographic-prediction (*p = 0.267*), but differed from semantic-prediction (*p corrected = 0.017*), with a trend relative to no-prediction (*p corrected = 0.052*). Accordingly, the profile differed between the two contexts that provided advance information about the word’s initial form (identity- and orthographic-prediction) and the two that did not (semantic- and no-prediction; *p = 0.023*), whereas semantic-prediction and no-prediction did not differ (*p = 0.552*). Post-word sensitivity to voicing therefore varied according to whether information about the word’s initial form had been available before onset. Full statistics and the remaining effects of the N400 ANOVAs are reported in Supplemental Information.

A Context x Block-Order interaction was also observed for the N400 (*F_9,81_ = 3.22*, *adjusted p < 0.005*, η*p² = 0.26*; Supplemental Information). EMG activity did not differ across contexts in the N400 window (*BF*□□ ≈ *9.36*; Supplemental Information).

### Anticipatory activity predicts subsequent N400 facilitation

Having established that both the PP and the subsequent N400 were modulated by predictive context (**Figures 2-3**), we next tested whether these responses were functionally related across participants. For each predictive context, predictive-minus-no-prediction difference scores were correlated across participants at each of the 30 electrodes used in the repeated-measures analyses (Materials and Methods).

PP was negatively related to the subsequent N400 (**Figure 4**). Using N400 difference scores computed with the canonical -200-to-0-ms baseline, significant negative correlations survived correction at 14 electrodes during identity-prediction (*r = -0.56* to *-0.68*) and 13 electrodes during orthographic-prediction (*r = -0.55* to *-0.68*), predominantly over central-to-posterior regions. To test whether this relationship was specific to contexts showing N400 facilitation rather than a by-product of the canonical baseline, the identity/orthographic composite was compared with semantic-prediction, which underwent the same baseline correction and showed a larger PP than no-prediction, but no reliable N400 modulation (see above). Over a parietal ROI (P3, Pz, P4), the PP-N400 correlation was more negative for the composite (*r = -0.593*) than for semantic-prediction (*r = -0.180*; one-sided paired permutation test, *p = 0.039*).

**Figure 4.**
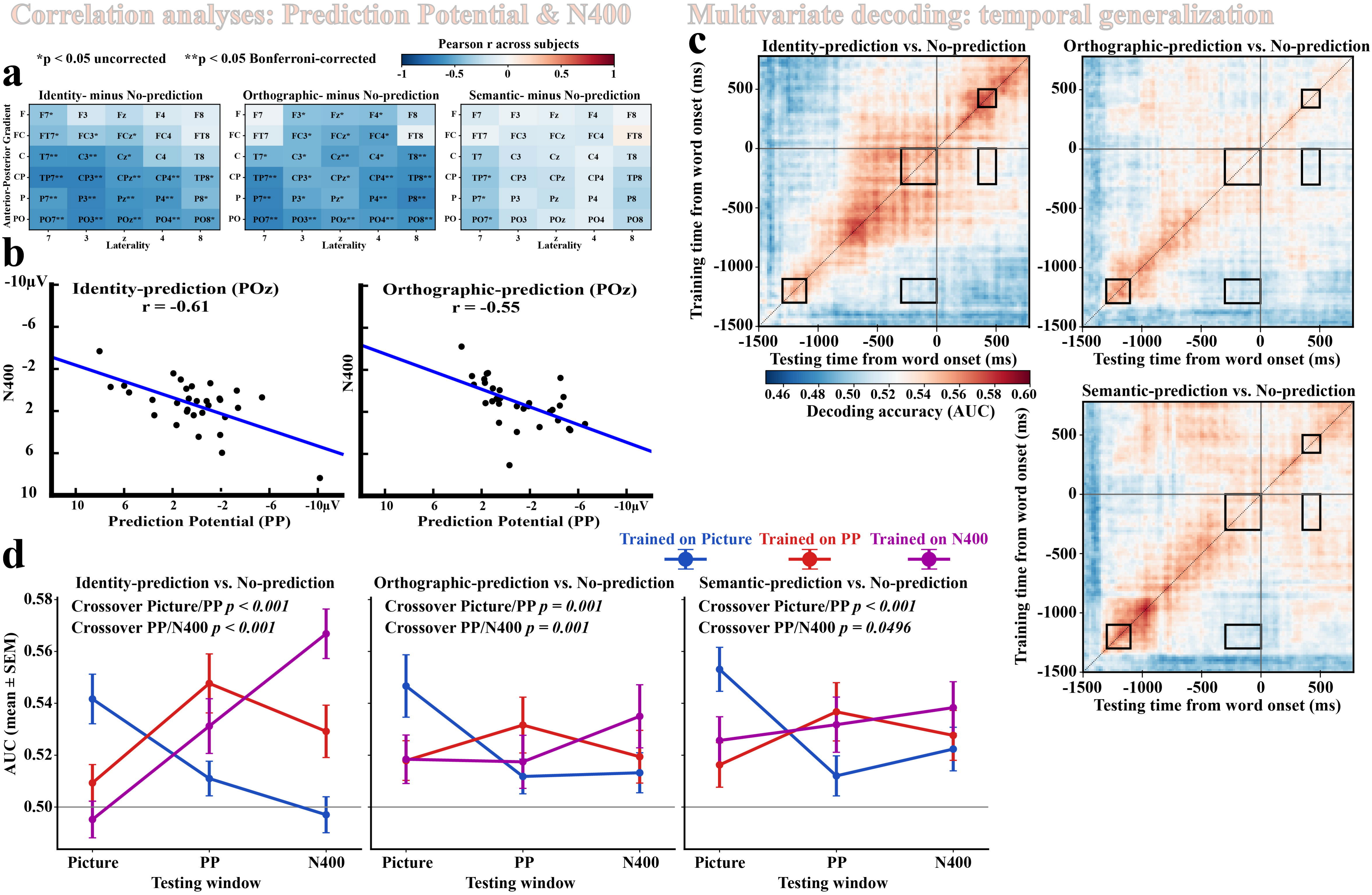
Relationships between anticipatory and word-evoked activity. (**a**) Correlations between the prediction potential (PP) and the subsequent N400. Electrode-wise Pearson correlations across participants are shown for the 30 electrodes included in the repeated-measures analyses, arranged by Laterality across columns (from far left, 7, to far right, 8) and Anterior-Posterior Gradient across rows (F to PO). Correlations were computed separately for identity-, orthographic-, and semantic-prediction, using difference scores relative to the no-prediction context (PP, -100 to 0 ms; N400, 350-500 ms, canonical pre-word baseline). Electrode labels are marked with one asterisk when the correlation was significant before correction but did not survive Bonferroni correction, with two asterisks when it remained significant after Bonferroni correction, and with no asterisk when it was not significant. (**b**) Representative significant correlations at POz for identity- and orthographic-prediction. Associations were negative, indicating that stronger anticipatory modulation was associated with greater subsequent N400 attenuation. (**c**) Group-average temporal generalization matrices for classifiers discriminating each predictive context from the no-prediction context, shown for identity-, orthographic-, and semantic-prediction. Classifiers trained at each time point (y-axis) were tested at every time point (x-axis); colour indicates decoding accuracy (AUC; chance = 0.5). Black boxes mark the windows used to compute crossover indices: picture-evoked (-1300 to -1100 ms), anticipatory (-300 to 0 ms), and word-evoked (350-500 ms), all relative to word onset. (**d**) Mean AUC for classifiers trained in each window (blue, picture-evoked; red, anticipatory; purple, word-evoked) and tested in each of the three windows. Crossing lines indicate that each window was best decoded by its own classifier, that is, that the two stages carried distinct codes. p values refer to the crossover indices tested against zero, Holm-corrected across the six tests. Error bars indicate standard error of the mean (SEM).

Because the -100-to-0-ms PP window overlapped the canonical N400 baseline, the analysis was repeated with a PP window that did not overlap it (-600 to -200 ms). Over the same parietal ROI, the PP-N400 correlation was negative for identity-prediction (*r = -0.60*) and orthographic-prediction (*r = -0.47*), but absent for semantic-prediction (*r = 0.04*), and was more negative for the identity/orthographic composite than for semantic-prediction (one-sided *p = 0.004*). The same specificity held when PP and N400 were computed on independent halves of the trials (mean r across splits: *identity -0.30*, *orthographic -0.15*, *semantic 0.10*; o*ne-sided p = 0.014*), although individual correlations were attenuated, as expected from the lower reliability of half-sample estimates. The negative PP-N400 relationship therefore cannot be attributed to the overlap between measurement windows or to shared trials.

Because stronger negative-going PP differences were associated with larger positive-going N400 attenuation, these correlations indicate that stronger anticipatory activity predicted greater subsequent facilitation, but only when the prediction specified the identity or the initial form of the upcoming word.

### Picture-evoked and anticipatory activity carry distinct codes, and word-evoked activity diverges from the anticipatory code with predictive precision

To test whether the stages identified above carried distinct neural codes, rather than differing only in timing, we used temporal generalization of single-trial decoding (**Figure 4c,d**). Classifiers discriminating each predictive context from the no-prediction context were trained in a picture-evoked, an anticipatory and a word-evoked window and tested in all three. If two windows shared a common code, a classifier trained in either window should generalize to the other; if they carried distinct codes, each window should be best decoded by its own classifier, yielding a positive crossover index (Materials and Methods).

In all three predictive contexts, picture-evoked and anticipatory activity carried distinct codes: each window was decoded better by the classifier trained on it than by the classifier trained on the other window (**Figure 4d**). The crossover index, which quantifies this advantage in AUC units, was 0.069 for identity-, 0.049 for orthographic- and 0.062 for semantic-prediction (all Holm-corrected p ≤ 0.002). This dissociation exceeded that observed between two windows within the anticipatory interval (*identity p = 0.003*, *orthographic p = 0.019*, *semantic p = 0.003*), and therefore cannot be explained by the advantage of a classifier in its own training window. It was also robust to the choice of window boundaries (Supplemental Information).

Anticipatory and word-evoked activity also differed (crossover index: *identity 0.054*, *Holm-corrected p < 0.001*; *orthographic 0.030*, *p = 0.001*; *semantic 0.016*, *p = 0.0496*), but this dissociation was graded with predictive precision. It exceeded the within-anticipatory reference only for identity-prediction (*p = 0.001*; *orthographic p = 0.11*; *semantic p = 0.40*), and was larger for identity- than for semantic-prediction (*p = 0.001*, and *p = 0.002* after controlling for the strength of anticipatory decoding) and, less reliably, than for orthographic-prediction (*p = 0.047*; *p = 0.08* after control). Thus, after word onset the anticipatory state persisted and overlapped with the word-evoked response, but the word elicited a distinct code mainly when its identity had been predicted. This ordering paralleled the graded N400 facilitation.

Both dissociations held in participants for whom the predictive and no-prediction blocks were adjacent in the session (identity, n = 24: *picture/anticipatory p = 0.006*, *anticipatory/word p < 0.001*; *orthographic, n = 23: p = 0.022* and *p = 0.014*), indicating that they did not depend on block distance. Re-referencing post-word activity to the canonical pre-word baseline yielded the same ordering across contexts (Supplemental Information).

## Discussion

The present study examined how contextual information is transformed into predictions and how those predictions shape the processing of incoming language. The neural response to the same pictures (**Figure 1**) differed according to how they could be used to constrain the upcoming word, showing that contextual processing itself was shaped by future predictive relevance (**Figure 2**). A distinct PP then emerged during the final several hundred milliseconds before word onset, with an organization that varied with the content and precision of the expected input (**Figure 2**), and word-evoked activity was modulated according to the resolution of the preceding prediction (**Figure 3**). Picture-evoked and anticipatory activity carried distinct neural codes in every predictive context, and stronger PP modulation predicted greater N400 attenuation only when predictions specified lexical identity or initial word form (**Figure 4a,b**). Prediction therefore emerged as a sequence of distinct but functionally linked stages: context is first selectively processed according to its future relevance, this information is then expressed in an anticipatory state, and the consequences of that state are observed in the altered processing of the incoming word.

### Pre-word predictive mechanisms

The present findings suggest that prediction begins by changing how contextual information itself is processed^4,5^. Although the physical pictures were identical across blocks, their early frontal responses differed according to whether, and how, they could be used to constrain the upcoming word^47^. Previous studies have shown that the processing of physically identical objects is shaped by current task goals^4,48–51^; here, however, the pictures were processed differently according to how their information could subsequently be used to predict another stimulus. The no-prediction context, which was known to be uninformative rather than mismatching^41^, showed the weakest picture-evoked response, consistent with reduced extraction of information for prospective use (see **Limitations**). Picture-evoked activity was also sensitive to which information was relevant: phonological properties of the picture name were expressed only when the name constrained the initial form of the upcoming word, whereas semantic properties were not expressed when prediction depended on word form. Semantic information about a depicted object may therefore be extracted by default, unless processing is directed toward the form of its name. Consistent with distributed sensorimotor accounts of language^52–54^, these semantic effects also differed in scalp distribution as a function of action relatedness^24,55–59^.

This early contextual modulation was temporally distinct from the later anticipatory negativity, which emerged only during the final ∼600 ms before word onset^24,33^ and developed during the anticipatory interval rather than continuing picture-evoked activity. Slow anticipatory potentials, including the contingent negative variation and the readiness potential, have long been considered to reflect the anticipation of upcoming events^33,60–62^; in line with previous studies^18^, we refer to the present negativity as a Prediction Potential because this term specifies its function, and because here its organization depended on the content and precision of what was predicted. This matters given recent debates over whether pre-word activity reflects genuine prediction rather than lingering contextual structure^14,20^. The semantic organization of the PP was absent when semantic information was irrelevant to prediction and differed between identity and category-level prediction, despite both relying on semantic information. Expectations are known to induce content-specific prestimulus activity^63^; the present results further indicate that this content depended on what made the word predictable and on how precisely it was constrained (**Figure 2f**). Moreover, picture-evoked and anticipatory activity carried distinct codes beyond the advantage of a classifier in its own training window (**Figure 4c,d**). Although some difference is expected given the different sensory input, this result argues against an account in which the PP merely maintains the picture-evoked representation until word onset. Together, these results support a two-stage pre-word mechanism in which contextual representations are first configured for future use and then transformed into a prediction whose content and precision reflect the structure of the expected input^15,21^.

### Post-word consequences of prediction

Identity-prediction produced the strongest N400 attenuation, orthographic-prediction a smaller one, and semantic-category prediction did not differ reliably from the no-prediction context, an ordering that was consistent across baselines (**Figure 3**). Post-word facilitation was thus not an all-or-none consequence of predictability but depended on how strongly the context constrained the representation of the upcoming item^24,31,64,65^. When lexical identity was specified, multiple properties of the word could be prepared in advance, including both its meaning and its form^66,67^; advance information restricted to the initial word form also facilitated processing, though to a lesser extent, consistent with a constraint compatible with multiple lexical candidates^65,67^. Stronger PP modulation was associated with greater N400 attenuation only in the two contexts showing reliable facilitation (**Figure 4a,b**), and this specificity held with non-overlapping windows and independent trials, excluding mathematical coupling between the two measures. Consistently, the word elicited a code distinct from the anticipatory one mainly when its identity had been predicted (**Figure 4c,d**). The graded post-word effects were thus not only preceded by distinct anticipatory states but were also quantitatively related to them.

The absence of N400 attenuation following semantic-category prediction contrasts with sentence and picture-word studies reporting reduced N400 responses for semantically related relative to unrelated continuations^30,41,68–72^. These paradigms compare different degrees of mismatch against an informative context, whereas the present no-prediction condition provided no systematic constraint. Under semantic-category prediction, the word was compatible with the predicted category but remained highly uncertain at the lexical level, and category-level preactivation may have been insufficient to reduce the N400 relative to a condition in which no specific expectation had been formed. N400 facilitation also did not simply reflect semantic relatedness between picture and word: in the orthographic-prediction context the word was unrelated in meaning to the picture, yet the N400 was reduced, whereas in the semantic-prediction context it was related, yet the N400 did not differ from the no-prediction context. Facilitation therefore followed how precisely the upcoming word was specified, not its semantic relation to the context.

The feature-specific analyses further showed that post-word processing retained information about what had been predictable. Semantic properties strongly modulated activity under identity-prediction, whereas the scalp distribution of the voicing effect was shared by identity- and orthographic-prediction, the two contexts providing advance information about word form. The voicing effect under orthographic-prediction is itself informative: the cue was orthographic, specifying the initial letter, whereas the feature modulating the response was phonological. This suggests that an orthographic cue is converted into a phonological expectation during the anticipatory interval, consistent with evidence that word-form prediction engages phonological representations^29,73^.

### Representation of membership

These results fit a view in which what is predicted is not a generic template of the next stimulus, but the information that makes it belong to its context^15,21^. In the Representation of Membership (RoM) framework, a context defines the set of items that would belong to it, and prediction specifies the features that define this set rather than a single item. Prediction is therefore partial by default, and its precision reflects how narrowly membership is defined, that is, how much variation in the input would still be tolerated as belonging to the context. Here, the same word could belong to the context as the name of the picture, as a word sharing its initial letter, or as a member of its semantic category, and neural activity at each stage tracked how precisely membership was specified rather than predictability as such. Predicting a specific word also specifies the reading of its meaning selected by the context, just as “bank” refers to a riverside or a financial institution depending on what precedes it; identity-prediction can thus constrain both form and meaning, whereas category-level prediction leaves both largely open. RoM does not posit a new mechanism but redescribes predictive processing in terms of what is represented. On this view, a partial overlap between anticipatory and word-evoked activity is expected, because the anticipatory state represents the conditions of membership that the word then satisfies, rather than a copy of the word itself.

The multivariate results suggest a further possibility. When the exact word is predicted, membership may be fully specified before word onset, so that the word elicits a distinct response that confirms it. When only a set of candidates is specified, as in orthographic- and semantic-prediction, membership cannot be resolved until the word is processed, and its computation may continue across word onset, yielding greater continuity between anticipatory and word-evoked codes. This interpretation should be considered with caution: in semantic-category prediction the N400 did not differ from the no-prediction context, so the code shared across word onset may simply reflect anticipatory activity persisting after the word.

### Limitations

Predictive relations of the kind studied here can only be established over blocks of trials, so slow-varying factors such as arousal or sustained attention cannot be excluded on design grounds alone. Three features of the results argue against a purely attentional account: the context effects were feature-selective rather than global; recognition accuracy exceeded 95% in every block, including the no-prediction block, although this near-ceiling measure is insensitive to graded differences in engagement; and the PP emerged only shortly before word onset rather than persisting throughout the interval. Nonetheless, a contribution of general task engagement to the reduced picture-evoked response in the no-prediction context cannot be fully excluded.

Because the same items recurred across blocks, presentation order may also have influenced the responses. Block order was counterbalanced with a Latin square, so that Context was not confounded with serial position, but Context x Block-Order interactions emerged (interpreted cautiously given 7-9 participants per sequence). Order effects particularly concern decoding, because classifier performance is insensitive to the sign of block differences. The multivariate dissociations held in participants for whom the relevant blocks were adjacent, a check that was not possible for semantic-prediction. Future studies could avoid this limitation by cueing the predictive relation on each trial.

The PP-N400 relationship was established with across-participant correlations, which do not by themselves test causality. Because the PP preceded the word, however, the N400 cannot have influenced it, and both measures were computed as within-participant differences from the no-prediction context, removing individual factors that affect all blocks alike. A common factor specific to the predictive contexts, such as engagement with the predictive relation, cannot be fully excluded, although it would be expected to operate also in the semantic-prediction context, in which no relationship was observed.

Finally, predictive engagement was established by instruction rather than measured directly, since overt anticipatory responses would have introduced production-related activity into the interval used to quantify prediction. The absence of an anticipatory effect therefore cannot distinguish the absence of a prediction from a prediction without a detectable scalp signature. This is mitigated by previous studies in which predictive constraint was independently quantified, for example through cloze probability, and which reported a PP with similar waveform, polarity, timing and left prefrontal distribution^18,33^.

### Conclusions

Prediction is context-dependent without being reducible to contextual processing itself. Contextual information was first selectively processed according to its future predictive use, after which a distinct anticipatory state emerged whose content and precision shaped the processing of the incoming word. Prediction should thus be understood as an intermediate transformation between context and perception, rather than as either a continuation of contextual activity or a reinstatement of the subsequent perceptual response. Future work will need to establish how these dependencies operate under more naturalistic conditions, where context and prediction unfold incrementally and are more difficult to dissociate experimentally.

## Materials and Methods

### Participants

Thirty-six participants took part in the experiment. Five were excluded from the analyses (excessive alpha activity, n = 1; excessive movement during the recording, n = 1; technical recording problems, n = 2; low signal quality, n = 1), yielding a final sample of 31 participants (19 female; mean age = 22.03 years, range = 20-27). All participants were native Italian speakers and right-handed (Italian version of the Edinburgh Handedness Inventory; mean laterality quotient = 70.03, range = 33.3-100), had no early bilingual exposure, reported no history of neurological or psychiatric disorders, and had normal or corrected-to-normal vision and hearing (Supplemental Information). All participants provided written informed consent and received monetary compensation for their participation. The study was conducted in accordance with the Declaration of Helsinki and was approved by the ethics committee “Comitato Etico di Area Vasta Emilia Centro”, protocol number EM255-2020_UniFe/170 592.

### Stimuli

The stimulus set comprised 84 colour photographs of individual objects, selected from the THINGS database^74^, and their 84 corresponding Italian written names (Table S1). Items belonged to four semantic categories (animals, tools, food, and environmental or architectural objects) and were retained only if name agreement exceeded 60% in a separate picture-naming study (N = 15; mean agreement > 90% in each category). Action-relatedness ratings were higher for food and tools than for animals and environmental/architectural objects and were strongly correlated between written words and their corresponding pictures (*r*□□ *= 0.71*, *p < 0.001*; **Figure 1e-g**). Accordingly, food and tools were grouped as action-related items and animals and environmental/architectural objects as non-action-related items, yielding 42 items in each semantic category. Initial voicing was used as the phonological feature of interest, with 42 voiced- and 42 voiceless-initial words. Across the semantic and voicing categories, items were matched for number of letters, number of syllables, surface-form frequency and lemma frequency (all *p* ≥ *0.08*). Within the experimental set, semantic-category prediction restricted the upcoming word to one of four categories of 21 items each, and orthographic-prediction to the items sharing its initial letter (on average 9.14 candidates, range 3-14). Initial voicing was unambiguously determined by the initial letter for all 84 items. Stimulus selection, norming and matching are described in detail in Supplemental Information.

### Experimental paradigm

The experiment comprised four blocks, each containing 84 picture-word trials. On each trial, a picture was presented for 500 ms, followed by a fixation cross for 1000 ms and a written word for 500 ms. The word was followed by a blank intertrial interval varying randomly between 1600 and 2000 ms (mean 1800 ms). Each block lasted approximately six minutes. Participants were instructed to maintain fixation, minimize movements, and attend closely to both the pictures and the words. The relation between each picture and the subsequent word differed across blocks and was explained to participants before each block: in the identity-prediction block, the word was the name of the picture (e.g., a picture of a whale followed by balena, “whale”); in the orthographic-prediction block, the word began with the same letter as the picture name; in the semantic-prediction block, picture and word belonged to the same semantic category; and in the no-prediction block, picture and word bore no systematic relation. No response was required during the blocks. At the end of each block, a brief two-alternative forced-choice picture-recognition test confirmed that participants attended to the stimuli in all blocks (accuracy > 95% in every block; no difference across blocks, *F_3,90_ = 0.18*, *p = 0.91*, η*p² = 0.006*). Picture-word pairing lists and trial orders were randomized across participants, and block order was counterbalanced (see Block order; details in Supplemental Information).

### Electrophysiological recordings and pre-processing

EEG was recorded from 64 active electrodes arranged according to the international 10-10 system (actiCAP, Brain Products GmbH, Gilching, Germany) at a sampling rate of 1000 Hz, with impedances below 10 kΩ and the tip of the nose as recording reference. Six peripheral electrodes were repositioned to record the vertical and horizontal electrooculogram and facial EMG over the zygomaticus major and buccinator muscles (Supplemental Information). Preprocessing was performed in EEGLAB. Noisy channels were interpolated, and the data were segmented into epochs from -1700 to 800 ms relative to word onset. Artifactual independent components were identified with runICA^75^ on a 1-Hz high-pass filtered copy of the data, classified with ICLabel^76^ and visual inspection, and removed from the 0.1-Hz high-pass filtered data (on average 8.9 components per participant, SD = 3.4). Epochs were then low-pass filtered at 20 Hz, baseline corrected to the 200 ms preceding picture onset (-1700 to -1500 ms relative to word onset), and rejected when amplitudes exceeded ±100 µV (±70 µV for the bipolar EOG channels). On average, approximately 96% of trials were retained per participant, with no difference across contexts (*F_3,90_ = 1.14*, *p = 0.34*, η*p² = 0.04*). Trials involving pictures that an individual participant failed to name in a picture-naming task at the end of the session were excluded from all four blocks for that participant (on average 1.77 trials per block). Because Semantic Features and Voicing were not perfectly crossed within the stimulus set, cells comprised 20 to 22 items.

### Experimental Design and Statistical Analysis

The study used a within-participant design (N = 31) with the factors Context (four levels), Semantic Features (action- vs non-action-related stimuli) and Voicing (voiced vs. voiceless); dependent variables were ERP mean amplitudes of picture-evoked activity, the Prediction Potential before noun onset, and the N400 after noun onset. Analyses comprised cluster-based permutation tests, repeated-measures ANOVAs and Bayesian tests, across-participant correlations, and multivariate decoding, as detailed below.

### Cluster-based permutation tests

Cluster-based permutation tests were used to identify spatiotemporally contiguous differences between each predictive context and the no-prediction context. Within-participant difference waves were entered into one-sample spatiotemporal cluster tests implemented in MNE-Python version 1.10.2^77^, with spatial adjacency defined from electrode positions, 5000 permutations, a cluster-forming threshold corresponding to p = 0.05, and a cluster-level significance threshold of p < 0.05. Electrode and latency search spaces were specified a priori on the basis of previous findings (Supplemental Information). Picture-evoked activity was tested over frontal electrodes (F1, Fz, F2, F3 and F4) from 0 to 400 ms after picture onset (-1500 to -1100 ms relative to word onset). Anticipatory activity was tested from -1000 to 0 ms over a left anterior and frontocentral set (AF7, AF3, F7, F5, F3, F1, FT7, FC5, FC3, FC1, T7, C5, C3 and C1)^17,18,24,25,33^. Both pre-word analyses used one-tailed tests of the directional hypothesis that activity would be more negative in each predictive context than in the no-prediction context. Word-evoked activity was tested over F1, Fz, F2, F3, F4, P1, Pz, P2, P3, and P4 with two-tailed tests, from 200 to 600 ms with the original pre-picture baseline and from 0 to 600 ms with the canonical pre-word baseline (-200 to 0 ms)^41^.

### Repeated-Measures ANOVAs

Mean amplitudes were extracted from a 30-electrode grid comprising six anterior-posterior levels and five laterality positions. The levels of the Anterior-Posterior Gradient are numbered from anterior to posterior as 1 = frontal (F), 2 = frontocentral (FC), 3 = central (C), 4 = centroparietal (CP), 5 = parietal (P) and 6 = parieto-occipital (PO). The levels of Laterality follow the numeric suffixes of the 10-10 system and are designated, from left to right, as 7 (far left), 3 (left medial), z (midline), 4 (right medial) and 8 (far right). Unless otherwise specified, mean amplitudes were analysed using repeated-measures ANOVAs with the within-participant factors Context (identity-prediction, orthographic-prediction, semantic-prediction, no-prediction), Semantic Features (action-related, non-action-related), Voicing (voiced, voiceless), Anterior-Posterior Gradient (six levels), and Laterality (five levels).

For picture-evoked activity, mean amplitude was measured from 250 to 350 ms after picture onset (-1250 to -1150 ms relative to word onset), a window centred on the peak of the grand-average waveform collapsed across all four contexts. Trials were classified according to the semantic and phonological properties of the picture name rather than those of the subsequent word, so that the same physical pictures contributed to the corresponding cells in every context. Anticipatory activity was quantified from -600 to 0 ms and, as a focused measure, from -100 to 0 ms before word onset, with trials classified according to the properties of the upcoming word. The temporal development of anticipatory activity was tested with a 2 x 4 (Latency x Context) ANOVA comparing an early (-900 to -800 ms) and a late (-100 to 0 ms) window, over the frontolateral electrodes F7, F5, F3, FT7, FC5, and FC3. N400 mean amplitude was measured from 350 to 500 ms after word onset, using both the original pre-picture baseline (-1700 to -1500 ms) and the canonical pre-word baseline (-200 to 0 ms). The canonical baseline, consistent with standard N400 methodology, was considered primary because it removes the contribution of the preceding Prediction Potential, whereas the pre-picture baseline retains the anticipatory state present at word onset (Supplemental Information). Semantic-prediction and no-prediction were compared on mean N400 amplitude with a Bayesian paired-samples t-test (default Cauchy prior, r = 0.707), reporting BF□□.

To assess whether ERP effects could reflect covert articulatory or other facial-muscle activity, mean EMG amplitudes (averaged across the two EMG channels) were analysed in the picture-evoked, anticipatory and N400 windows with one-factor repeated-measures ANOVAs (Context), complemented by Bayesian repeated-measures ANOVAs (BF□□). For all repeated-measures ANOVAs, normality was assessed using Shapiro-Wilk tests and visual inspection of histograms and Q-Q plots, with no systematic or substantial violations observed. When the assumption of sphericity was violated, Greenhouse-Geisser corrections were applied; in these cases, adjusted p values are reported together with the corresponding ε value. Significant main effects and interactions were further examined using planned comparisons with Bonferroni correction for multiple comparisons. Effect sizes are reported as partial eta squared (ηp²).

### Block order

Block order was counterbalanced with four cyclic sequences forming a Latin square, so that in the original design each context occurred once in each serial position. After the exclusion of five participants, the four sequences were represented by 7, 8, 7 and 9 participants, so that serial positions remained approximately balanced across contexts. Effects of Context therefore reflect averages over serial positions and cannot be attributed to a systematic association between a given context and a given position. To check for order-related effects, Block-Order was entered as a four-level between-participant factor in separate mixed-design ANOVAs of picture-evoked amplitude (250-350 ms), anticipatory amplitude (-600 to 0 ms) and N400 amplitude (350-500 ms), with Context as a four-level within-participant factor (Supplemental Information). Given the small number of participants in each sequence (n = 7-9), these analyses were intended to detect gross order effects rather than to provide well-powered tests of sequence-specific differences. Order effects on decoding were addressed separately (see Multivariate decoding).

### Correlation analyses

To examine whether individual differences in anticipatory activity were related to subsequent word processing, electrode-wise Pearson correlations were computed across participants. For each participant, mean amplitudes were first calculated separately for the four contexts after collapsing across stimuli, semantic features, and voicing. Prediction-related difference scores were then obtained for each of the three predictive contexts by subtracting the no-prediction context from the corresponding predictive context. This subtraction was used to minimize between-participant differences in overall signal magnitude and signal-to-noise ratio, thereby isolating the prediction-related modulation rather than absolute amplitude levels. Correlations were computed separately for each predictive-context contrast and each of the 30 electrodes in the six-by-five scalp grid.

For each electrode and predictive-context contrast, the anticipatory difference score from -100 to 0 ms was correlated with the N400 difference score from 350 to 500 ms. The N400 was quantified using the canonical -200-to-0-ms pre-word baseline, consistent with standard practice in the N400 literature and allowing the word-evoked response to be measured relative to the immediately preceding anticipatory state. This choice was particularly important here because the PP immediately preceded word onset and there was no reason to assume that this anticipatory activity terminated abruptly at target presentation; even if the underlying process ceased at word onset, residual activity would be expected to decay over time. Thus, using the canonical baseline minimized carry-over of the PP into the subsequent N400 measure and provided a cleaner estimate of word-evoked processing.

Because the canonical N400 baseline overlaps temporally with the interval used to quantify the PP, however, a negative PP-N400 association could in principle be partly influenced by mathematical coupling. We therefore performed a control analysis designed to test whether the observed negative relationship was specific to contexts showing a reliable N400 effect rather than a generic consequence of the baseline procedure. We focused on a parietal ROI comprising P3, Pz, and P4, representative of the canonical N400 scalp distribution. Identity- and orthographic-prediction were combined because both showed reliable N400 modulation and significant PP-N400 correlations (**Figure 4**), and this composite was contrasted with semantic-prediction, which underwent the same baseline correction and showed a larger PP than no-prediction but neither a reliable N400 modulation nor significant PP-N400 correlations. The two dependent correlation coefficients were compared using a one-sided paired permutation test with 100,000 Monte Carlo iterations, preserving within-participant dependency by randomly swapping each participant’s composite and semantic PP-N400 pairs between conditions.

Because this approach still relied on an anticipatory window (-100 to 0 ms) that overlapped with the canonical N400 baseline, two further analyses tested the PP-N400 relationship under conditions in which mathematical coupling could not arise. First, the PP was measured in a window that did not overlap the canonical baseline (-600 to -200 ms relative to word onset; original pre-picture baseline), and correlated with the N400 (350-500 ms; canonical -200-to-0-ms baseline) over the same parietal ROI (P3, Pz, P4). As above, the correlation for the composite of identity- and orthographic-prediction was compared with that for semantic-prediction using a one-sided paired permutation test (10,000 iterations, randomly swapping each participant’s composite and semantic PP-N400 pairs). Second, to exclude coupling arising from shared trials, PP and N400 were computed on independent halves of the trials. For each participant, the trials of each block (including the no-prediction block) were randomly split into two halves. The PP difference score (-600 to -200 ms) was computed from one half and the N400 difference score from the other, and the procedure was repeated over 200 random splits in both directions. Correlations were averaged across splits. Specificity was tested with the statistic r(semantic) - mean[r(identity), r(orthographic)]. Its null distribution was obtained by permuting the context labels within participants (2,000 permutations, one-sided).

All electrode-wise correlations were two-tailed. To control for multiple comparisons, Bonferroni correction was applied separately within each predictive-context contrast across the 30 electrodes.

### Multivariate decoding

To test whether picture-evoked, anticipatory and word-evoked activity carried distinct neural codes, we used time-resolved decoding with temporal generalization^78^. Analyses were performed on single trials (the same trials as in the ERP analyses), using all 57 EEG channels (nose reference; pre-picture baseline from -1700 to -1500 ms). Data were averaged in 40-ms windows advanced in 20-ms steps. For each participant, a shrinkage linear discriminant analysis classifier (shrinkage λ = 0.2) was trained to discriminate each predictive context from the no-prediction context, separately for identity-, orthographic- and semantic-prediction. Each channel was z-scored using the mean and standard deviation of the training set. Performance was estimated with 5-fold cross-validation using contiguous folds of trials and quantified as the area under the receiver operating characteristic curve (AUC; chance = 0.5). Classifiers trained at each time window were tested at every time window, yielding a temporal generalization matrix for each contrast and participant. Analyses were implemented in custom Python code (NumPy, SciPy); data were imported with MNE-Python^77^.

To test whether two processing stages shared a common code, we compared how well classifiers generalized within and across stages. For two windows A and B, we computed a crossover index as (A→A - B→A) - (A→B - B→B), where X→Y denotes the AUC of a classifier trained in window X and tested in window Y. A positive index indicates that each window is best decoded by its own classifier, that is, that the two windows carry distinct codes. Three windows were defined on the basis of the univariate results: picture-evoked (-1300 to -1100 ms relative to word onset, i.e., 200-400 ms after picture onset), anticipatory (-300 to 0 ms) and word-evoked (350-500 ms after word onset). For each contrast, the picture/anticipatory and anticipatory/word indices were tested against zero across participants (two-tailed one-sample t-tests), with Holm correction across the six tests.

Because a classifier may perform better in its own training window even when the underlying code does not change, each between-stage index was compared with a within-stage index computed between two windows inside the anticipatory interval (-640 to -480 ms vs -160 to 0 ms). The temporal separation of these two windows was comparable to that of the anticipatory/word pair, and all windows in this analysis were 160 ms long (picture-evoked: -1300 to -1140 ms; word-evoked: 350-510 ms). Robustness to window choice was assessed by recomputing these comparisons over a grid of alternative window boundaries (Supplemental Information). Contexts were compared on the anticipatory/word index with paired t-tests, also after regressing out the strength of anticipatory decoding (within-window AUC, after removing participant means).

Because AUC is insensitive to the sign of a difference, differences between blocks associated with their serial position can increase decoding even when block order is counterbalanced. The main analysis was therefore repeated in the subset of participants for whom the predictive and no-prediction blocks were adjacent in the session; this was not possible for semantic-prediction, which was never adjacent to the no-prediction block. Finally, the decoding was repeated after re-referencing post-word activity to the canonical pre-word baseline (-200 to 0 ms; Supplemental Information).

## Data availability

The complete stimulus set used in the present study is provided in **Table S1**. For each of the 84 items, the table reports the Italian word, its English translation, semantic category, initial-voicing classification, lexical length, lexical frequency and other relevant information. The images themselves are available from the THINGS database^74^. Pre-processed EEG data and the analysis code supporting the reported results are available from the corresponding author upon reasonable request. The complete norming dataset, including additional rating dimensions and the full validation of the stimulus set, will be reported separately.

## Acknowledgments

This work was partially supported by the EU-Horizon Europe funding programme for research and innovation under grant agreement ID 101120727 (PRIMI - Performance in Robots Interaction via Mental Imagery).

