## Supplemental Information for "Same Context, Different Predictions and Perceptions: Predictive Processing in Language Comprehension Unfolds in Distinct Stages"

**Abbreviated title: Context, prediction and perception in language**

Luigi Grisoni^1^, Maria Palmieri^1,2^, Gaia Palma^1,2^, Giacomo Koch^1,2,3^, Alessandro D’Ausilio^1,2^, Luciano Fadiga^1,2^

**Affiliations:**

*^1^ Center for Translational Neurophysiology of Speech and Communication, Istituto Italiano di Tecnologia, Ferrara, Italy.*

*^2^Department of Neuroscience and Rehabilitation, Section of Physiology, Università di Ferrara, Ferrara, Italy.*

*^3^Experimental Neuropsychophysiology Lab, Fondazione Santa Lucia IRCCS, Rome, Italy.*

*Correspondence to:

Luigi Grisoni, Ph.D.

*Center for Translational Neurophysiology of Speech and Communication*

Istituto Italiano di Tecnologia (IIT)

Via Fossato di Mortara 19, 44121 Ferrara, Italy

e-mail: luigi.grisoni@iit.it

Keywords: Language Understanding, Perception, Predictive processing, Prediction Potential, N400, EEG, event-related potentials (ERPs).

**Supplemental Results**

**Picture-evoked activity.** The 250-350 ms analysis window fell within the latency range identified by the cluster-based permutation tests and was centred on the approximately 300-ms frontal peak of the grand-average waveform collapsed across all conditions. Semantic features (action- vs non-action-related nouns; **Figure 1e-g**) and initial voicing were examined; voicing was selected as a phonological feature to test whether picture-name information relevant to predicting the initial form of the upcoming word was selectively represented.

Follow-up multivariate contrasts for the Context x Semantic Features x Voicing x Gradient interaction were conducted separately for semantic and voicing effects within each context. Because four context-specific tests were performed for each type of information, p values were Bonferroni-corrected within the semantic and voicing families (p corrected = p uncorrected x 4). The Semantic Features x Gradient interaction was significant in the identity-prediction context (*Wilks' λ = 0.565*, *F_5,26_ = 4.01*, *p corrected = 0.032*) and in the no-prediction context (*Wilks' λ = 0.562*, *F_5,26_ = 4.06*, *p corrected = 0.030*), did not reach the corrected threshold in the semantic-prediction context (*Wilks' λ = 0.592*, *F_5,26_ = 3.58*, *p corrected = 0.054*), and was absent in the orthographic-prediction context (*Wilks' λ = 0.721*, *F_5,26_ = 2.01*, *p corrected = 0.444*). The Voicing x Gradient interaction was significant only in the orthographic-prediction context (*Wilks' λ = 0.514*, *F_5,26_ = 4.91*, *p corrected = 0.011*); voicing effects were not significant in the identity-prediction, semantic-prediction or no-prediction contexts (all *p corrected > 0.1*).

Further significant effects of the ANOVA were main effects of Gradient (*F_5,150_ = 163.2*, *adjusted p < 0.001*, *ε = 0.22*, *ηp² = 0.84*) and Laterality (*F_4,120_ = 26.1*, *adjusted p < 0.001*, *ε = 0.55*, *ηp² = 0.47*), and interactions of Semantic Features x Gradient (*F_5,150_ = 13.6*, *adjusted p < 0.001*, *ε = 0.22*, *ηp² = 0.31*), Voicing x Gradient (*F_5,150_ = 16.0*, *adjusted p < 0.001*, *ε = 0.27*, *ηp² = 0.35*), Context x Laterality (*F_12,360_ = 2.57*, *adjusted p = 0.03*, *ε = 0.46*, *ηp² = 0.08*), Voicing x Laterality (*F_4,120_ = 3.88*, *adjusted p < 0.02*, *ε = 0.57*, *ηp² = 0.11*), Gradient x Laterality (*F_20,600_ = 11.2*, *adjusted p < 0.001*, *ε = 0.26*, *ηp² = 0.27*), and Voicing x Gradient x Laterality (*F_20,600_ = 2.6*, *adjusted p = 0.03*, *ε = 0.30*, *ηp² = 0.08*).

In a mixed-design ANOVA on picture-evoked amplitude collapsed across electrodes, with Context as within-participant factor and Block-Order as between-participant factor, the Context x Block-Order interaction was significant (*F_9,81_ = 6.5*, *adjusted p < 0.001*, *ε = 0.97*, *ηp² = 0.42*).

A repeated-measures ANOVA revealed no significant effect of Context on EMG amplitude during the picture-evoked window (*F_3,90_ = 1.71*, *adjusted p = 0.18*, *ε = 0.95*, *ηp² = 0.05*), and the Bayesian repeated-measures analysis provided strong evidence for the null hypothesis (*BF₀₁ ≈ 44.7*). The lack of EMG modulation argues against covert articulation, supporting the interpretation that these effects reflect neural rather than muscle-related activity.

**Anticipatory activity (Prediction Potential).** In the 2 x 4 (Latency x Context) ANOVA, the main effect of Latency was significant (*F_1,30_ = 9.21*, *p = 0.005*, *ηp² = 0.23*), reflecting greater negativity immediately before word onset than at the beginning of the anticipatory interval.

The Context x Semantic Features x Gradient interaction was characterized by comparing the two semantic conditions at each of the six anterior-posterior levels within each context (Bonferroni correction across levels). In the identity-prediction context, semantic modulation was significant at the parietal (Gradient 5: *F_1,30_ = 9.86*, *p corrected = 0.023*) and parieto-occipital levels (Gradient 6: *F_1,30_ = 14.43*, *p corrected = 0.004*). No semantic differences were detected at any level in the orthographic-prediction or no-prediction contexts (all *uncorrected p > 0.49*). In the semantic-prediction context, differences were nominally significant at fronto-central levels (Gradients 2-4), with the strongest effect at Gradient 3 (*F_1,30_ = 7.78*, *p uncorrected = 0.009*, *p corrected = 0.054*). The semantic effect differed between identity- and semantic-prediction at Gradient 3 (*F_1,30_ = 11.19*, *p corrected = 0.013*), Gradient 4 (*F_1,30_ = 14.53*, *p corrected = 0.004*), Gradient 5 (*F_1,30_ = 10.65*, *p corrected = 0.017*) and Gradient 6 (*F_1,30_ = 8.51*, *p corrected = 0.04*).

The Context x Voicing x Gradient interaction did not yield reliable simple effects in either pre-word window (-600 to 0 ms and -100 to 0 ms), despite the significant omnibus interaction. Two factors may contribute: voiced and voiceless onsets, like most phonological features, recruit closely neighbouring and spatially overlapping auditory-motor representations within perisylvian language regions, which scalp EEG may be unable to separate, and the approximately twenty trials per cell available for these analyses limit the precision of the simple-effect estimates.

The same ANOVA was performed on mean amplitude during the final 100 ms before word onset. Both critical interactions were again significant (Context x Semantic Features x Gradient: *F_15,450_ = 2.96*, *adjusted p = 0.03*, *ε = 0.25*, *ηp² = 0.09*; Context x Voicing x Gradient: *F_15,450_ = 3.57*, *adjusted p = 0.008*, *ε = 0.32*, *ηp² = 0.11*), indicating that the modulation by predicted information persisted immediately before word presentation; because the two intervals produced the same critical effects, follow-up analyses focused on the broader -600-to-0-ms interval. Further significant effects were a main effect of Laterality during the last 100 ms (*F_4,120_ = 7.34*, *adjusted p = 0.002*, *ε = 0.49*, *ηp² = 0.20*) and interactions of Context x Semantic Features (-600 to 0 ms: *F_3,90_ = 3.40*, *adjusted p = 0.03*, *ε = 0.97*, *ηp² = 0.10*; -100 to 0 ms: *F_3,90_ = 3.34*, *adjusted p = 0.03*, *ε = 0.89*, *ηp² = 0.10*) and Gradient x Laterality (-600 to 0 ms: *F_20,600_ = 12.58*, *adjusted p < 0.001*, *ε = 0.19*, *ηp² = 0.3*; -100 to 0 ms: *F_20,600_ = 9.56*, *adjusted p < 0.001*, *ε = 0.24*, *ηp² = 0.24*).

In a mixed-design ANOVA on anticipatory amplitude (-600 to 0 ms) collapsed across electrodes, with Context as within-participant factor and Block-Order as between-participant factor, the Context x Block-Order interaction was significant (*F_9,81_ = 4.14*, *adjusted p < 0.001*, *ε = 1*, *ηp² = 0.31*).

A repeated-measures ANOVA revealed no significant effect of Context on EMG amplitude during the anticipatory interval (*F_3,90_ = 0.47*, *adjusted p = 0.7*, *ε = 1*, *ηp² = 0.02*), and the Bayesian repeated-measures analysis provided strong evidence for the null hypothesis (*BF₀₁ ≈ 521.7*).

**Word-evoked activity (N400)**

Under the original pre-picture baseline, the orthographic-prediction cluster (~200 to ~365 ms) was in the direction opposite to the canonical N400 reduction: with anticipatory activity retained, the sustained negativity preceding the word carried over into the early post-word interval, so that orthographic-prediction remained more negative than no-prediction before any facilitation could be expressed. Under this baseline the early post-word interval is therefore dominated by the preceding anticipatory state, and a clear N400-like attenuation was observed only following identity-prediction, in which the pre-word difference was offset by a larger post-word reduction. Because the canonical baseline removes amplitude differences that themselves differed across contexts, the two baselines are considered jointly. The cluster-based and mean-amplitude analyses are complementary, the former testing for spatiotemporally contiguous differences over a restricted electrode set and the latter for mean amplitude across the full electrode grid in a fixed window.

*Pre-picture baseline ANOVA (350-500 ms).* In the 4 (Context) x 2 (Semantic Features) x 2 (Voicing) x 6 (Anterior-Posterior Gradient) x 5 (Laterality) ANOVA on data referenced to the original -1700 to -1500 ms baseline, the main effect of Context (*F_3,90_ = 13.56*, *adjusted p < 0.001*, *ε = 0.81*, *ηp² = 0.31*) reflected the smallest N400 in the identity-prediction condition, an intermediate response in the orthographic-prediction condition, and larger responses in the semantic-prediction and no-prediction conditions. Additional effects involved Gradient (*F_5,150_ = 39.96*, *adjusted p < 0.001*, *ε = 0.22*, *ηp² = 0.57*), Laterality (*F_4,120_ = 15.74*, *adjusted p < 0.001*, *ε = 0.48*, *ηp² = 0.34*), Context x Laterality (*F_12,360_ = 7.60*, *adjusted p < 0.001*, *ε = 0.47*, *ηp² = 0.20*), Gradient x Laterality (*F_20,600_ = 3.06*, *adjusted p = 0.012*, *ε = 0.29*, *ηp² = 0.09*), and Context x Gradient x Laterality (*F_60,1800_ = 2.32*, *adjusted p = 0.01*, *ε = 0.28*, *ηp² = 0.07*). No effects involving Semantic Features or Voicing were observed.

*Semantic Features x Laterality comparisons (canonical baseline).* In the identity-prediction context, semantic modulation was significant at far-left (electrodes-7: *F_1,30_ = 18.23*, *p corrected < 0.001*), left (electrodes-3: *F_1,30_ = 19.26*, *p corrected < 0.001*), midline (electrodes-z: *F_1,30_ = 16.98*, *p corrected = 0.001*), right (electrodes-4: *F_1,30_ = 12.01*, *p corrected = 0.008*) and far-right electrodes (electrodes-8: *F_1,30_ = 14.81*, *p corrected = 0.003*). No semantic modulation was detected in the orthographic-prediction or no-prediction contexts (all *uncorrected p ≥ 0.384* and *0.514*, respectively). In the semantic-prediction context, a nominal effect at far-left electrodes (electrodes-7: *F_1,30_ = 4.79*, *p uncorrected = 0.037*) did not survive correction (*p corrected = 0.183*); no differences were observed at the remaining positions (all *p ≥ 0.137*). Relative to orthographic-prediction, the identity-prediction effect differed at electrodes-3 (*F_1,30_ = 11.83*, *p corrected = 0.009*), midline-z (*F_1,30_ = 10.06*, *p corrected = 0.017*), electrodes-4 (*F_1,30_ = 9.40*, *p corrected = 0.023*) and electrodes-8 (*F_1,30_ = 9.09*, *p corrected = 0.026*). Identity-prediction also differed from semantic-category prediction at all five levels (all *p corrected ≤ 0.017*) and from no-prediction at all five levels (all *p corrected ≤ 0.028*). This broadly distributed semantic modulation occurred within the overall attenuation of the N400 in the identity-prediction context; the effect therefore did not reflect an enhanced post-word response but a semantic modulation of the degree of N400 attenuation.

*Voicing x Gradient comparisons (canonical baseline).* Identity-prediction was used as the reference condition because it provided the most precise prediction of the upcoming word and produced the strongest overall N400 attenuation, and was compared with each of the three remaining contexts (Bonferroni correction across the three comparisons). Identity- and orthographic-prediction did not differ (*Wilks' λ = 0.79*, *F_5,26_ = 1.37*, *p = 0.267*), whereas identity-prediction differed from semantic-prediction (*Wilks' λ = 0.55*, *F_5,26_ = 4.27*, *p corrected = 0.017*); the comparison with no-prediction pointed in the same direction but did not survive correction (*Wilks' λ = 0.61*, *F_5,26_ = 3.39*, *p corrected = 0.052*). The grouping of identity- and orthographic-prediction versus semantic- and no-prediction was tested directly: the Voicing x Gradient profile differed between the two groups (*Wilks' λ = 0.62*, *F_5,26_ = 3.16*, *p = 0.023*), whereas semantic-prediction did not differ from no-prediction (*Wilks' λ = 0.86*, *F_5,26_ = 0.81*, *p = 0.552*). The effect was most clearly expressed under identity-prediction, where the complete word form could be anticipated, but its overall anterior-posterior profile was shared with orthographic-prediction, in which only partial information about the initial segment was available.

*Other effects (canonical baseline ANOVA).* Additional significant effects involved Gradient (*F_5,150_ = 106.28*, *adjusted p < 0.001*, *ε = 0.24*, *ηp² = 0.77*); Laterality (*F_4,120_ = 9.52*, *adjusted p < 0.001*, *ε = 0.55*, *ηp² = 0.24*); Context (*F_3,90_ = 18.80*, *p < 0.001*, *ηp² = 0.38*); Context x Semantic Features (*F_3,90_ = 6.66*, *p < 0.001*, *ηp² = 0.18*); Context x Voicing (*F_3,90_ = 4.11*, *adjusted p = 0.02*, *ε = 0.83*, *ηp² = 0.12*); Context x Laterality (*F_12,360_ = 13.49*, *adjusted p < 0.001*, *ε = 0.60*, *ηp² = 0.31*); Voicing x Laterality (*F_4,120_ = 4.48*, *adjusted p = 0.01*, *ε = 0.61*, *ηp² = 0.13*); Gradient x Laterality (*F_20,600_ = 5.28*, *adjusted p = 0.001*, *ε = 0.20*, *ηp² = 0.15*); Semantic x Voicing x Laterality (*F_4,120_ = 7.39*, *adjusted p = 0.002*, *ε = 0.50*, *ηp² = 0.20*); Context x Gradient x Laterality (*F_60,1800_ = 3.93*, *adjusted p < 0.001*, *ε = 0.33*, *ηp² = 0.12*); and Context x Voicing x Gradient x Laterality (*F_60,1800_ = 1.82*, *adjusted p = 0.04*, *ε = 0.33*, *ηp² = 0.06*).

*Block order.* In a mixed-design ANOVA on N400 amplitude (350-500 ms, canonical baseline) collapsed across electrodes, with Context as within-participant factor and Block-Order as between-participant factor, the main effect of Context (*F_3,81_ = 23.15*, *adjusted p < 0.001*, *ε = 1*, *ηp² = 0.46*) and the Context x Block-Order interaction (*F_9,81_ = 3.22*, *adjusted p < 0.005*, *ε = 1*, *ηp² = 0.26*) were significant.

*EMG.* With the canonical baseline, the repeated-measures ANOVA revealed no significant effect of Context on EMG amplitude in the N400 window (*F_3,90_ = 2.52*, *adjusted p = 0.07*, *ε = 1*, *ηp² = 0.08*), and the Bayesian analysis provided moderate evidence for the null hypothesis (*BF₀₁ ≈ 9.36*).

**Multivariate decoding**

*Robustness to window choice.* The comparisons between between-stage and within-anticipatory crossover indices were recomputed over a grid of 160-ms windows: picture-evoked window starting 160, 200, 240 or 280 ms after picture onset; late anticipatory window ending 80, 40 or 0 ms before word onset; early anticipatory reference window starting 700, 640, 580 or 520 ms before word onset; word-evoked window starting 300, 350 or 400 ms after word onset. Only combinations in which the two anticipatory windows did not overlap were retained, yielding 48 combinations for the picture/anticipatory comparison and 36 for the anticipatory/word comparison. The picture/anticipatory dissociation exceeded the within-anticipatory reference (positive difference, *p < 0.05*) in 100% of combinations for identity-prediction, 71% for orthographic-prediction (median p = 0.009; no combination with a negative mean) and 100% for semantic-prediction. The anticipatory/word dissociation exceeded the reference in 97% of combinations for identity-prediction, 42% for orthographic-prediction (median *p = 0.12*) and in none for semantic-prediction (median *p = 0.56*).

*Canonical baseline.* The decoding was repeated after re-referencing post-word activity to the mean of the -200-to-0-ms pre-word interval. Pre-word data were unchanged, and the picture/anticipatory crossover indices were accordingly similar (*identity 0.070*, *orthographic 0.052*, *semantic 0.062*). The anticipatory/word crossover was larger in all contexts (*identity 0.155*, *orthographic 0.117*, *semantic 0.091*; all *p ≤ 0.012*), with the same ordering as under the pre-picture baseline. This inflation is expected: because the anticipatory state decays after word onset, subtracting its pre-word level introduces a mirror image of the PP into the post-word window, which reduces generalization between the two windows in every context. Because this artefact scales with the strength of anticipatory decoding (slope of the anticipatory/word index on anticipatory decoding strength: 1.9, compared with 0.2 under the pre-picture baseline), differences between contexts were not significant under the canonical baseline (identity vs semantic: *p = 0.10*; identity vs orthographic: *p = 0.36*; effect of context: *p = 0.11*). The pre-picture baseline, which leaves the anticipatory state in the post-word window and therefore makes the test of a distinct word-evoked code conservative, was used for the main analysis.

**Supplemental Methods**

**Participants.** Thirty-six participants took part in the experiment. Five were excluded from the analyses: one because of excessive alpha activity, one because of excessive movement during the recording, two because of a technical recording problem, and one because of low-quality signal. The final sample therefore comprised 31 participants (19 female; mean age = 22.03, years range = 20-27). All participants were native Italian speakers with no early bilingual exposure, defined here as no regular use of a second language in the home or in immersive settings before the age of eight. As in the general Italian population, participants had received classroom instruction in a second language from primary school onwards, but none reported habitual daily use of a language other than Italian.

Right-handedness was required as a prerequisite for participation and was reconfirmed before EEG recording. Right-handedness was assessed using the Italian version of the Edinburgh Handedness Inventory adapted by Salmaso and Longoni^1^. A laterality quotient (LQ) was calculated as [(R - L)/(R + L)]*100, where R and L represent the summed right- and left-preference scores, respectively. Scores range from -100 (fully left-lateralized) to +100 (fully right-lateralized), with 0 indicating no lateral preference. Participants showed a mean LQ of 70.03 (range: 33.3-100), confirming right-handedness across the sample. All participants reported no history of neurological or psychiatric disorders and had normal or corrected-to-normal vision and hearing. All participants provided written informed consent before the experiment and received monetary compensation for their participation. The study was conducted in accordance with the Declaration of Helsinki and was approved by the ethics committee “Comitato Etico di Area Vasta Emilia Centro”, protocol number EM255-2020_UniFe/170 592. The final sample size was consistent with contemporary N400 research and exceeded the average reported in a systematic review of studies in healthy adults^2^.

**Stimuli.** The stimulus set comprised 84 colour photographs of individual objects and their 84 corresponding Italian written names (**Table S1**). The images were selected from the THINGS database, a large collection of naturalistic object images spanning 1854 object concepts^3^. Images were selected to depict a single, clearly identifiable object presented prominently in the foreground, avoiding scenes or displays containing multiple objects. The selected items belonged to four broad semantic categories: animals, tools, food, and environmental or architectural objects, such as walls, columns, traffic lights and street lamps. Because the present analyses did not distinguish among these four categories, they were subsequently collapsed into the broader semantic grouping described below. The stimulus set was initially screened through a picture-naming study conducted with participants (N = 15) who did not take part in the EEG experiment. Participants named each image using the first noun that came to mind, and only images reaching a name-agreement threshold greater than 60% were retained. Although the inclusion threshold for the picture naming task was set at 60% name agreement, mean agreement exceeded 90% in each semantic category, meaning that more than 90% of participants typically produced the same noun for a given image. The selected images and their corresponding words were then evaluated in separate online norming studies. Written words were rated on 7-point Likert scales for action relatedness, imageability, sensory richness and emotional arousal. Pictures were independently rated for action relatedness, familiarity, typicality and emotional arousal. These norms, together with a complete description and validation of the stimulus set, will be reported in a separate study currently in preparation.

The written names were additionally controlled for lexical length and frequency from the Italian CORIS/CODIS corpus (<https://corpora.ficlit.unibo.it/coris_ita.html>).

Across the semantic and voicing categories used in the experiment, items were matched for number of letters, number of syllables, surface-form frequency and lemma frequency (action-related vs. non-action-related and voiced vs. voiceless items; Wilcoxon rank-sum tests, all p ≥ 0.08). Frequency measures were obtained from the Italian CORIS corpus^4^. For four items whose lemma was not correctly identified by the corpus lemmatizer (meridiana, melone, torta, bottone), lemma frequency was computed as the summed frequency of the singular and plural noun forms.

Action-relatedness ratings differed across the four semantic categories, *Friedman’s χ²_3_ = 32.28*, *p < 0.001*, *Kendall’s W = 0.51*. Food and tool items received higher ratings than animal and environmental/architectural items, whereas animals did not differ from environmental/architectural and food did not differ from tools after correction for multiple comparisons. Furthermore, action-relatedness ratings were strongly correlated between written words and their corresponding pictures, *r_82_ = 0.71*, *p < 0.001*, indicating that this semantic property was consistently expressed across the two stimulus formats (**Figure 1e-g**). Accordingly, food and tools were grouped as action-related items, and animals and environmental/architectural as non-action-related items, yielding 42 items in each broader semantic category. Initial voicing was used as the phonological feature of interest. Across the full stimulus set, the two voicing categories were perfectly balanced, with 42 voiced- and 42 voiceless-initial words.

The predictive relations differed in the degree and type of constraint they imposed on the upcoming word. Identity-prediction specified a unique item. Semantic-category prediction constrained the expected word at the level of semantic category: on the basis of both the task instructions and the regularities encountered during the block, participants could anticipate that an animal would be followed by another animal, a food item by another food item, a tool by another tool, and an architectural/environmental item by another item from the same category. This manipulation therefore constrained semantic features without necessarily implying that participants represented the upcoming word as one of the 21 specific items belonging to that category in the experimental set. Orthographic-prediction, by contrast, constrained the initial letter of the upcoming word. Within the 84-item experimental set, the number of items sharing a given initial letter was: P = 14, M = 12, L = 11, B = 8, C = 8, T = 8, S = 7, F = 5, G = 4, R = 4, and V = 3 (**Table S1**). Accordingly, each item belonged to an initial-letter candidate set containing on average 9.14 items (range: 3-14). This modest variability reflected the distribution of initial letters within the stimulus set and is reported here to characterize the degree of orthographic constraint within the task, rather than lexical competition in the language as a whole (**Table S1**). Finally, the initial consonants were also characterized for manner and place of articulation to assess potential phonological confounds; these properties were broadly comparable across the four semantic categories (**Table S1**). Because the orthographic cue specified the initial letter whereas the analysed phonological feature was initial voicing, the correspondence between the two was verified across the stimulus set. Initial voicing was unambiguously determined by the initial letter for all 84 items in the present materials. Although some Italian initial graphemes can have more than one phonemic realization in the language at large, alternative realizations of *c* are consistently voiceless, whereas alternative realizations of *g* are consistently voiced. The grapheme *s* can vary in voicing in Italian more generally; however, *s*-initial items represented only 7 of the 84 stimuli (8.3%), and all seven were voiceless in the present stimulus set.

**Experimental paradigm.** The relationship between each picture and the subsequent word differed across the four blocks and was explained to participants before the beginning of each block. In the identity-prediction block, the word was the conventional name of the preceding picture (e.g., a picture of a whale followed by the word *balena* (“whale”)). In the orthographic-prediction block, participants were informed that the word would begin with the same letter as the name of the picture. At the beginning of the orthographic-prediction block the rule was illustrated using an example not included in the experimental stimulus set (e.g., a picture of a planet followed by a word beginning with the letter *p*). In the semantic-prediction block, the picture and word belonged to the same semantic category: an animal predicted another animal, a tool another tool, a food item another food item, and an environmental or architectural object another item from the same category. Finally, in the no-prediction block, participants were informed that the picture and word bore no systematic relation. At the end of each block, participants completed a brief 10-trial two-alternative forced-choice recognition test (with trials randomly selected by the experimental software from a pool of 20 predefined picture pairs) in which they selected which of two pictures had appeared in the immediately preceding block. Chance performance was 50%. All participants included in the final sample exceeded 95% accuracy in every block (mean accuracy per block: identity-prediction 97%, orthographic-prediction 97%, semantic-prediction 98%, no-prediction 97%), and a repeated-measures ANOVA with Context as a four-level factor revealed no difference across blocks (*F_3,90_ = 0.18*, *p = 0.91*, *ηp² = 0.006*). Because the test comprised only ten trials and performance approached ceiling, this measure provides evidence that participants attended to the stimuli in all four blocks rather than a sensitive index of graded attentional engagement.

For each of the three blocks involving non-identical picture-word pairs, four pairing lists were combined with three trial-order randomizations, yielding 12 possible sequences. For each of these blocks four pairing lists were created to increase variability in the specific picture-word associations. Pairings varied across lists while preserving the defining relation of each block, and the lists were distributed across participants. For each block, participants were randomly assigned to one of these randomized sequences. Block order was counterbalanced across participants using four cyclic sequences, with nine participants initially assigned to each order. Following the exclusion of five participants, the four block orders were represented by 7, 8, 7, and 9 participants, respectively: no-prediction, orthographic- prediction, semantic- prediction, and identity-prediction (*n = 7*), orthographic- prediction, semantic- prediction, identity- prediction, and no-prediction (*n = 8*), identity-prediction, no-prediction, orthographic-prediction, and semantic-prediction (*n = 7*), and semantic-prediction, identity-prediction, no-prediction, and orthographic-prediction (*n = 9*). Because picture-word pairings were fixed in the identity-prediction block, a single list was used, for which 12 trial-order randomizations were generated. Participants were assigned to a block order and, for each block, to one of the corresponding randomized sequences. Participants were seated comfortably at a desk in front of the monitor, with an unobstructed view of the screen. Chair height was adjusted individually to ensure comfortable and clear viewing. They were instructed to attend closely to all stimuli, fixate the central cross whenever it was displayed, keep both feet flat and still on the floor, minimize eye and body movements, and avoid touching the EEG cap during the recording.

**Electrophysiological recordings and pre-processing.** EEG was recorded from 64 active scalp electrodes arranged according to the international 10-10 system. EEG was recorded using a 64-channel actiCAP system with active, preamplified electrodes (Brain Products GmbH, Gilching, Germany) at a sampling rate of 1000 Hz. Electrode impedances were checked before recording and maintained below 10 kΩ. The most peripheral electrodes, which are typically more susceptible to noise, were repositioned to record ocular and facial muscle activity: Fp1 was placed over the left zygomaticus major muscle (EMG1), whereas Fp2 was positioned near the left corner of the mouth over the buccinator muscle (EMG2). FT9 and TP9 were placed above and below the right eye, respectively, to record the vertical electrooculogram (VEOG), while TP10 and FT10 were positioned lateral to the left and right eyes, respectively, to record the horizontal electrooculogram (HEOG). The electrode normally assigned to Iz was placed on the tip of the nose and used as the recording reference, whereas the electrode normally assigned to AFz was repositioned at FCz.

EEG preprocessing was performed in EEGLAB^5^. First, the small number of noisy channels identified for some participants was interpolated. Two otherwise identical datasets were then created. One dataset was high-pass filtered at 0.1 Hz and the other at 1 Hz, in both cases using fourth-order Butterworth filters. The continuous data were subsequently segmented into epochs extending from -1700 to 800 ms relative to word onset. Each epoch included the 200-ms pre-picture interval, the 500-ms picture presentation, the 1000-ms fixation interval preceding word onset, the 500-ms word presentation, and the subsequent 300-ms post-word interval.

Independent component analysis was performed on the 1-Hz dataset using the EEGLAB runICA algorithm^5^, with dimensionality reduced to 32 independent components. The resulting ICA weight matrix was then transferred to the corresponding 0.1-Hz dataset, from which artifactual components were identified and removed. Component selection followed a semi-automatic procedure. ICLabel^6^ was first used to flag components classified as Eye, Muscle, Heart, or Line Noise with a probability greater than 80%. All flagged components were then visually inspected, together with the remaining components, to verify the classifications and identify any additional artifactual components. On average, 8.9 independent components were removed per participant (*SD = 3.4*), and all participants in the final sample fell within two standard deviations of this mean.

At the end of the experimental session, participants completed a picture-naming task that was not analyzed in the present study. The naming responses were used only to identify pictures that individual participants failed to name correctly. Trials involving these pictures were excluded from all four comprehension blocks for that participant, because an incorrect or unavailable picture name would compromise the intended picture-word relationship, particularly in the identity- and initial-letter-prediction conditions. On average, 1.77 trials per block were excluded for each participant on this basis (*SD = 1.94*, *range = 0-8*).

The epoched EEG data were low-pass filtered at 20 Hz using a fourth-order zero-phase Butterworth filter and were subsequently baseline corrected using the -1700 to -1500 ms interval relative to word onset, corresponding to the 200-ms period preceding picture onset. Following ICA-based signal correction, bipolar electrooculogram channels were computed as VEOG = VEOGUP - VEOGDOWN and HEOG = HEOGSx - HEOGDx. The original monopolar EOG channels were then disabled, while all remaining EEG channels were retained.

Residual artifacts were then identified using amplitude thresholds. For the 36 selected fronto-central EEG channels and the bipolar HEOG and VEOG channels, epochs were marked as bad when amplitudes exceeded ±100 µV. A stricter threshold of ±70 µV was applied separately to the HEOG and VEOG channels.

Following artifact rejection using canonical voltage thresholds, an average of approximately 96% of trials was retained per participant, with all participants falling within two standard deviations of the sample mean. A repeated-measures ANOVA on the number of retained trials, with Context as a four-level within-participant factor, revealed no effect of Context (*F_3,90_ = 1.14*, *p = 0.34*, *ηp² = 0.04*) indicating that comparable numbers of trials contributed to the ERP averages across the four contexts. The Semantic features and Voicing factors were not perfectly crossed within the stimulus set: animals and environmental/architectural each comprised 10 voiced- and 11 voiceless-initial items, whereas food and tools each comprised 11 voiced- and 10 voiceless-initial items, yielding cells of 20 to 22 items.

**Statistical analysis.** The electrode and latency search spaces were specified a priori to test the study hypotheses on the basis of previous findings concerning the expected temporal and spatial distributions of picture-evoked, anticipatory, and word-evoked activity. Picture-evoked activity was tested over frontal electrodes (F1, Fz, F2, F3 and F4) from -1500 to -1100 ms relative to word onset, corresponding to 0-400 ms following picture onset. The frontal search space was motivated by evidence that the neural processing of visual objects is strongly modulated by task context and by the observer's intended use of the stimulus^7^. Anticipatory activity was tested from -1000 to 0 ms, spanning the entire fixation-cross period, over a left anterior and frontocentral set comprising AF7, AF3, F7, F5, F3, F1, FT7, FC5, FC3, FC1, T7, C5, C3 and C1. This electrode set was selected a priori because previous studies have reported greater negative-going activity for predictive than for non-predictive contexts over these prefrontal and anterior scalp regions^8-12^. Both pre-word analyses (i.e., picture-evoked and PP) used one-tailed tests assessing the directional hypothesis that activity would be more negative in each predictive context than in the no-prediction context. The two N400 analyses were two-tailed, because the direction of post-word differences could vary across predictive contexts depending on the information preactivated before word onset. Word-evoked activity was tested using two complementary N400 analyses over frontal and parietal electrodes: F1, Fz, F2, F3, F4, P1, Pz, P2, P3, and P4. The first analysis examined the 200-600 ms interval while retaining the original pre-picture baseline (i.e., -1700 to -1500 ms). The second examined the full 0-600 ms post-word interval after applying the canonical pre-word baseline correction from -200 to 0 ms relative to word onset^13^. The three planned contrasts compared the identity-, orthographic-, and semantic-prediction contexts separately with the no-prediction context.

N400 mean amplitude was measured in the canonical 350-500 ms interval following word onset. The same Context x Semantic Features x Voicing x Anterior-Posterior Gradient x Laterality ANOVA was performed on amplitudes computed using both the original pre-picture baseline (-1700 to -1500 ms) and a canonical pre-word baseline (-200 to 0 ms). The canonical pre-word baseline was considered the primary reference for the N400 analyses because it is consistent with standard N400 methodology and isolates the word-evoked response from the anticipatory activity that immediately precedes target onset. By referencing each context to its own -200-to-0-ms pre-word level, this baseline removes the contribution of the Prediction Potential from the subsequent N400 measure and therefore provides a cleaner estimate of processing elicited by the incoming word itself. The original pre-picture baseline was retained only as a complementary analysis, because post-word amplitudes referenced to this earlier interval necessarily include the anticipatory state present at word onset. Accordingly, the canonical baseline was used for the main interpretation of N400 effects, whereas the original baseline was treated as a supplementary characterization of the cumulative activity unfolding from picture presentation through word processing. Because the contexts differed during the pre-word interval, the canonical baseline also changes the relative positioning of the conditions; however, this is an intended consequence of isolating the word-evoked response from preceding anticipatory activity rather than a reason to treat the two baselines as equivalent alternatives. A Bayesian paired-samples t-test was conducted on mean N400 amplitude (350-500 ms; -200-to-0-ms baseline), collapsed across the 30-electrode grid, to compare the semantic-prediction and no-prediction contexts, using a default Cauchy prior (*r = 0.707*) and reporting BF₀₁.

**Table S1.** Stimulus characteristics for the 84 experimental items. For each stimulus, the table reports the English translation, semantic category, initial-voicing classification (+ voiced; - voiceless), initial phone, word length in letters, word length in syllables, manner and place of articulation of the initial phone, and word-form and lemma frequency in Italian (CORIS).
